# Benchmarking oxygen-independent fluorescent reporters in *Porphyromonas gingivalis*: eUnaG2 and its tandem derivative enable single-cell and biofilm imaging

**DOI:** 10.64898/2026.12.09.772482

**Authors:** Kimihiro Abe, Hiroko Yahara, Ryoma Nakao, Takehiro Yamaguchi, Yukihiro Akeda

## Abstract

*Porphyromonas gingivalis* is a keystone pathogen in periodontitis. A deeper understanding of its pathogenicity requires analysis of the expression and function of virulence-related genes in living cells; however, the anaerobic conditions required for its growth preclude the use of conventional oxygen-dependent reporter proteins such as green fluorescent protein. We therefore evaluated six oxygen-independent fluorescent reporters in *P. gingivalis*. A single copy of each reporter gene, placed under a constitutive promoter (P*fdx*), was integrated into the chromosome of *P. gingivalis* ATCC 33277, and the resulting strains were compared by fluorescence measurement and microscopy. eUnaG2 and its tandem derivative constructed in this study (Td-eUnaG2), which bind bilirubin, were substantially brighter than the other reporters. Notably, strains expressing either fluoresced on blood-containing agar without added bilirubin. Genetic fusion of eUnaG2 to the C-termini of ComEA and ComEC revealed that both proteins localize to the cell periphery, showing that eUnaG2 also functions as a translational fluorescent tag. Moreover, Td-eUnaG2, the brightest reporter in this study, allowed imaging of mono-(*P. gingivalis*) and dual-species biofilms by confocal laser-scanning microscopy. These data establish eUnaG2 and Td-eUnaG2 as practical fluorescent reporters for gene expression analysis, protein localization, and fluorescence labeling of living *P. gingivalis* cells.

## 1 Introduction

Periodontal disease is one of the most prevalent chronic diseases worldwide (Kassebaum *et al*., 2014), affecting nearly 60% of adults aged 65 years and older in the United States (Eke *et al*., 2018). Moreover, it may be linked to systemic comorbidities such as cardiovascular diseases, rheumatoid arthritis, and Alzheimer’s disease (Kim & Pang, 2025). Periodontitis arises from dysbiosis in polymicrobial communities that inhabit subgingival biofilms (Darveau, 2010, Lamont *et al*., 2018). Among such oral bacteria, *Porphyromonas gingivalis*, a Gram-negative, obligate anaerobic bacterium, has emerged as a major focus of dental research and is recognized as a keystone pathogen for its central role in the progression of periodontitis (How *et al*., 2016, Curtis *et al*., 2025).

The virulence of *P. gingivalis* is expressed in accordance with an extensive repertoire of virulence-related factors, including the major and minor fimbriae (Fim and Mfa) and gingipains (RgpA, RgpB, and Kgp) (Kadowaki *et al*., 2000, Zenobia & Hajishengallis, 2015). Many of the virulence factors are translocated to the cell surface via the type IX secretion system (T9SS). Despite decades of extensive research characterizing these virulence factors, our understanding of how *P. gingivalis* regulates gene expression during biofilm formation, host tissue invasion, and intracellular survival remains incomplete, partly because the available methods are destructive. *In situ* detection of a specific bacterial species within oral multispecies communities has largely depended on fluorescently labeled antibodies or oligonucleotide probes after fixation and permeabilization of the biofilm (Kolenbrander *et al*., 2010), thereby masking the dynamics of bacterial behavior during biofilm development. To fill the knowledge gap, the development of genetic tools for live-cell imaging and dynamic gene expression analysis is essential.

To date, studies of gene expression in *P. gingivalis* have relied heavily on transcriptomic and proteomic analyses (Xia *et al*., 2007, Kuboniwa *et al*., 2009, Hirano *et al*., 2012, Romero-Lastra *et al*., 2017). While powerful, these approaches provide only a snapshot of a single growth stage and require cell destruction, precluding observation of temporal dynamics within a single population. Furthermore, bulk measurements can mask the phenotypic heterogeneity of gene expression at the single-cell level (Elowitz *et al*., 2002, An & Parsek, 2007), a critical factor for understanding how a subpopulation of *P. gingivalis* adapts to fluctuating environmental conditions or host defense systems. Consequently, there is an urgent need for non-destructive reporter systems that function reliably within the physiological constraints of this organism.

Green fluorescent protein (GFP) and its derivatives have revolutionized the study of bacterial physiology by enabling visualization of gene expression and protein localization dynamics at the single-cell level (Tsien, 1998). However, GFP maturation requires molecular oxygen to oxidize an internal triplet amino acid residue within the chromophore. Therefore, the obligate anaerobic lifestyle of *P. gingivalis* is the primary technical obstacle to the use of the conventional fluorescent proteins in this organism.

To overcome this limitation, recent advancements in protein engineering have introduced oxygen-independent fluorescent proteins (Streett *et al*., 2021). These include flavin-binding fluorescent proteins (FbFPs) derived from bacterial light-oxygen-voltage (LOV) sensing domains (Drepper *et al*., 2007, Buckley *et al*., 2015, Flores-Ibarra *et al*., 2024) and a bilirubin-binding protein, UnaG, isolated from Japanese eels (Kumagai *et al*., 2013). Unlike GFPs, these proteins do not require oxygen for maturation, because they bind a small fluorogenic molecule (*e.g.,* flavin mononucleotide [FMN] for FbFPs; bilirubin for UnaG variants) to emit fluorescence. In addition, these proteins are relatively small (14−16 kDa), reducing the structural constraints imposed by fusing to a protein of interest.

In this study, we describe the construction and validation of oxygen-independent fluorescent reporter systems for *P. gingivalis*. Six candidate reporters were expressed as single-copy chromosomal reporters under a common constitutive promoter, and their brightness was compared in bulk and single-cell measurements. We subsequently characterized the ligand dependence of the best-performing reporters. These reporters enabled us visualization of protein localization in *P. gingivalis* and detection of mono- and dual-species anaerobic biofilms via confocal imaging. Taken together, these genetic tools provide a practical route to fluorescence imaging of *P. gingivalis*.

## 2 Materials and methods

### 2.1 Bacterial strains and culture conditions

The bacterial strains used in this study are listed in Table S1. *P. gingivalis* strains and *F. nucleatum* ATCC 23726 were grown at 37 °C under anaerobic conditions: 10% H2, 10% CO2, and 80% N2 (Nakao *et al*., 2006). Brain-Heart Infusion medium (BHI; #237500; Becton Dickinson and Company [BD], NJ, USA) supplemented with 5 μg/ml hemin and 1 μg/ml menadione (BHI-HM) was routinely used as the liquid medium. For cultivation on agar plates, we used enriched tryptic soy agar (27.5 g/l tryptic soy broth [#211825; BD], 5 g/l BHI [BD], 1 g/l L-cysteine, and 15 g/l Bacto agar [#214010; BD]) supplemented with 5 μg/ml hemin and 1 μg/ml menadione (eTSB-HMA) and BHI-HM added by 5% defibrinated sheep blood and solidified with 15 g/l Bacto agar (BD) (BHI-HMBA).

2.2 Construction of *P. gingivalis* strains

The PCR primers and reporter genes used in this study are listed in Tables S2 and S3, respectively. Homology arms corresponding to the regions upstream and downstream of the intergenic region between *PGN_0032* and *PGN_0033* were amplified from *P. gingivalis* ATCC 33277 genomic DNA using the primer sets PKB-428/513 and PKB-419/429, respectively. The promoter regions of *fdx* (*PGN_0895*), *HU* (*PGN_0235*), and *omp41* (*PGN_0729*), including their 5′-untranslated regions, were amplified using the primer sets PKB-907/752, PKB-749/750, and PKB-753/754, respectively. *Nluc*, synthesized by Eurofins Genomics, Inc. (Tokyo, Japan), was amplified using the primer set PKB-755/735 (5′-phosphorylated). A rho-independent terminator derived from *spoVG* of *Bacillus subtilis* strain 168 was obtained by PCR using the primer set PKB-734 (5′-phosphorylated)/026. The *Nluc* and *spoVG* terminator fragments were ligated using T4 DNA Ligase (#6023; TaKaRa Bio, Shiga, Japan), and the ligation product was amplified by PCR using the primer set PKB-755/026. The *ermF* gene was amplified by PCR from the genomic DNA of an erythromycin-resistant *P. gingivalis* strain (Abe *et al*., 2024) using the primer set PKB-301/302. The upstream and downstream homology arms, one of the *fdx*, *HU*, or *omp41* promoters, *Nluc*, the *spoVG* terminator, and *ermF* were assembled by overlap extension PCR (OE-PCR) using the primer set PKB-428/429. The resulting product was introduced into *P. gingivalis* ATCC 33277 via natural competence (Abe *et al*., 2024) and integrated into the intergenic region between *PGN_0032* and *PGN_0033* by a double-crossover homologous recombination event. Transformants were selected on BHI-HMBA containing 10 μg/ml erythromycin.

To construct the fluorescent reporter-expressing strains, the upstream homology arm−P*fdx* promoter region and the *spoVG* terminator−downstream homology arm region were amplified from the genomic DNA of the Nluc-expressing strain with the primer sets PKB-428/984 and PKB-025/429, respectively. *pFAST*, *FbFP*, *UnaG*, *eUnaG*, and *eUnaG2*, synthesized by Eurofins Genomics, Inc., were amplified using the primer sets PKB-777/778, PKB-779/780, PKB-781/783, PKB-782/783, and PKB-782/796, respectively. *Td-eUnaG2* was generated by joining two copies of *eUnaG2*, amplified using the primer sets PKB-782/798 and PKB-797/796, respectively, by OE-PCR using the primer set PKB-782/796. The homology arms, P*fdx*, each fluorescent reporter gene, the *spoVG* terminator, and *ermF* were assembled by OE-PCR using primers PKB-428/429, and the product was introduced into *P. gingivalis* ATCC 33277. Transformants were selected as described above.

To construct the ComEA−eUnaG2 and ComEC−eUnaG2-expressing strains, *comEA* and *comEC* were amplified using the primer sets PKB-942/943 and PKB-966/949, respectively. The upstream homology arm−P*fdx* region and the GS linker−*eUnaG2*−*spoVG* terminator−*ermF*−downstream homology arm region were amplified from the genomic DNA of the eUnaG2-expressing *P. gingivalis* using the primer sets PKB-428/984 and PKB-939/429, respectively. The homology arms, P*fdx*, either *comEA* or *comEC*, the GS linker−*eUnaG2* fusion, the *spoVG* terminator, and *ermF* were assembled by OE-PCR using primers PKB-428/429 and then introduced into *P. gingivalis* ATCC 33277. Transformants were selected as described above.

### 2.3 Luciferase assay

*P. gingivalis* strains expressing Nluc were grown in liquid BHI-HM at 37°C under anaerobic conditions and harvested at 16, 24, and 32 h. The optical density at 600 nm (OD600) was measured using a spectrometer (DU530; Beckman Coulter, Tokyo, Japan) prior to the assay. One microliter of culture was mixed with 100 μl of PBS containing 0.1% Triton X-100 and 20 μM coelenterazine h (#035-22991; Fujifilm Wako Pure Chemical Corp., Osaka, Japan) at room temperature, and subsequently, bioluminescence was measured using a Cytation 5 microplate reader (BioTek Instruments, Inc., VT, USA). Bioluminescence (RLU) was normalized by the OD600.

### 2.4 Fluorescence assay

*P. gingivalis* strains expressing fluorescent proteins were grown on eTSB-HMA at 37 °C for 2 days under anaerobic conditions. Colonies were scraped from the plates, resuspended in PBS, and adjusted to an OD600 of 1.0. One hundred microliters of each suspension was supplemented with the appropriate fluorogens (2 μM HMBR for pFAST; 10 μM bilirubin [Figure 2A] or 0−100 μM bilirubin [Figure 2B] for the UnaG variants) and incubated at 37 °C for 10 min. Fluorescence was measured with a Cytation 5 microplate reader at excitation and emission wavelengths of 480 and 520 nm, respectively. Fluorescence values were plotted after subtracting the fluorescence of the parental strain (ATCC 33277) as background. For strains expressing eUnaG2 or Td-eUnaG2 grown on BHI-HMBA, colonies were resuspended in PBS to an OD600 of 1.0, and the fluorescence of 100 μl of each suspension was measured without added bilirubin.

**Figure 1.**
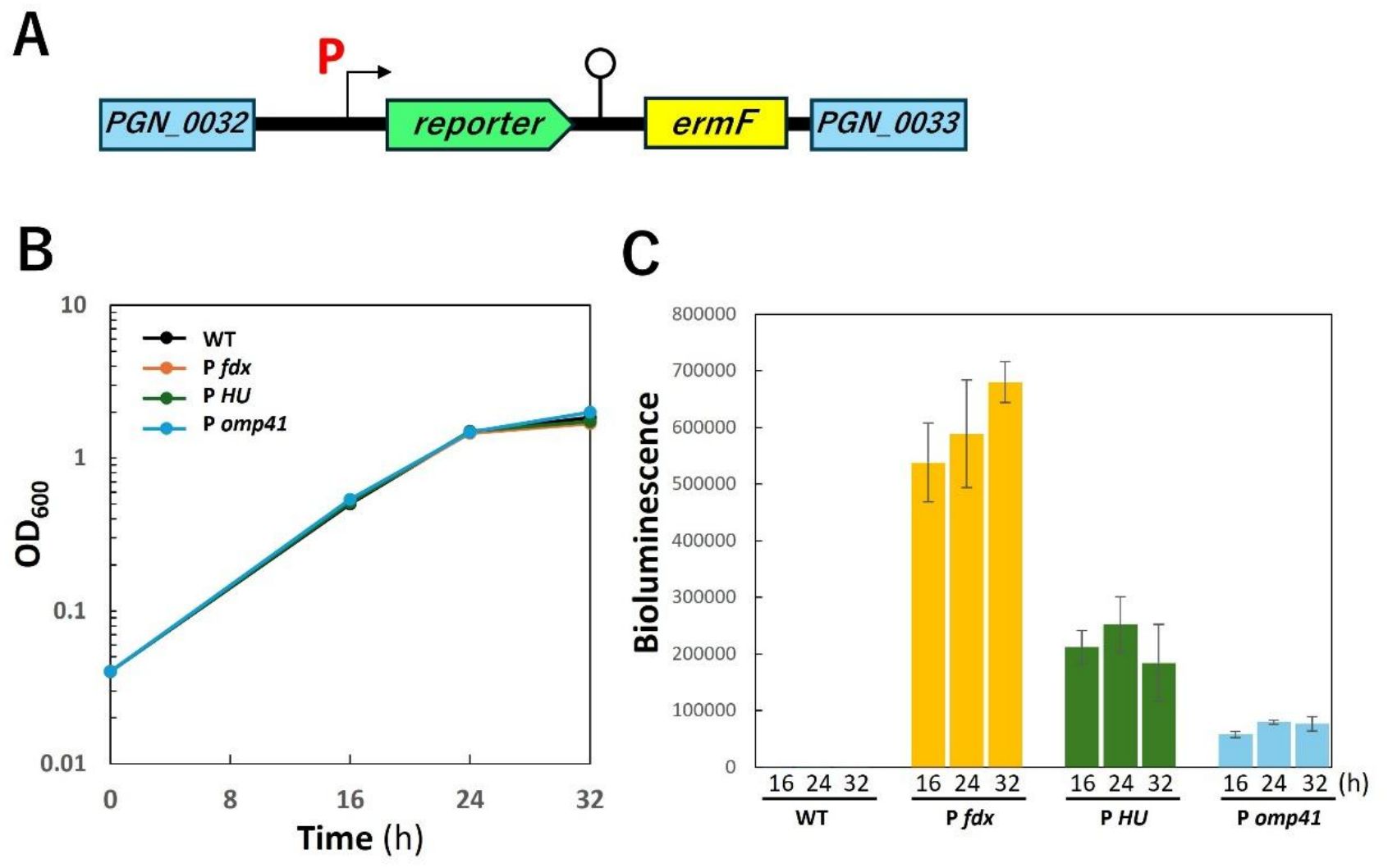
Construction of a fluorescent reporter system for *P. gingivalis*. (**A**) Schematic of the reporter construct used in this study. A single copy of each reporter gene (*Nluc* or a green fluorescent reporter gene) under a constitutive promoter (P*fdx*) was integrated into the intergenic region between *PGN_0032* and *PGN_0033*. The lollipop symbol indicates the transcriptional terminator. (**B**) Growth curve. *P. gingivalis* wild type (WT) and strains in which *Nluc* was placed under P*fdx*, P*HU*, and P*omp41* were grown at 37 °C in liquid BHI-HM under anaerobic conditions. Optical density at 600 nm was measured at 16, 24, and 32 h. (**C**) Luciferase assay. Bioluminescence at 16, 24, and 32 h was measured using coelenterazine *h* and normalized to OD600. Data are expressed as the mean ± SD of three independent experiments.

**Figure 2.**
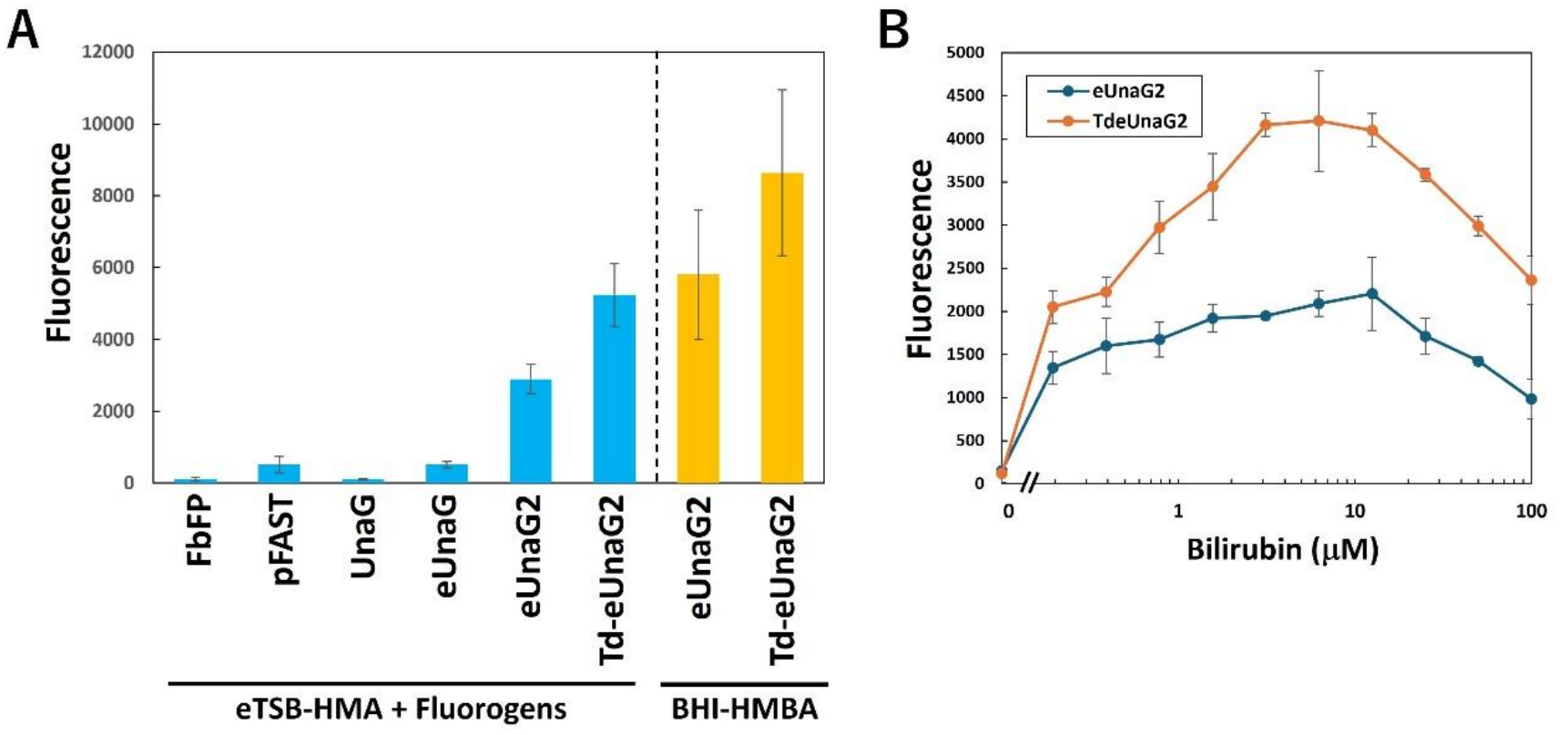
Benchmarking of green fluorescent reporter candidates and bilirubin dependence of eUnaG2 and Td-eUnaG2 in *P. gingivalis*. (**A**) *P. gingivalis* strains expressing FbFP, pFAST, UnaG, eUnaG, eUnaG2, or Td-eUnaG2 were grown on eTSB-HMA for 2 days. Colonies were scraped, suspended in PBS, and adjusted to an OD600 of 1.0. The respective fluorogens were added to the suspensions as described in the Materials and Methods, and the suspensions were incubated for 10 min before measurement. Green fluorescence was measured using a Cytation 5 microplate reader. BHI-HMBA indicates eUnaG2- and Td-eUnaG2-expressing strains grown on BHI-HMBA containing blood. Their colonies were adjusted with PBS to an OD600 of 1.0. Fluorescence was measured without the addition of bilirubin. Fluorescence values were plotted after subtracting the fluorescence of the parental strain as background. Data are means ± SD of three independent experiments. (**B**) Bilirubin dose dependence of eUnaG2 and Td-eUnaG2. Cell suspensions of the eUnaG2- and Td-eUnaG2-expressing strains were prepared as described in (A). Bilirubin was added to the suspensions at the indicated concentrations, and the suspensions were incubated for 10 min before fluorescence measurement. Data are expressed as the mean ± SD of three independent experiments.

For the plate assay, *P. gingivalis* strains were grown for 2 days at 37 °C under anaerobic conditions on eTSB-HMA, eTSB-HMA containing 10 μM bilirubin, or BHI-HMBA. The plates were imaged on a blue LED transilluminator with an amber filter (#296-36431; Fujifilm Wako Pure Chemical Corp.).

### 2.5 Fluorescence microscopy

Cell resuspensions were prepared as described above with the appropriate fluorogens. For the eUnaG2-, ComEA−eUnaG2-, and ComEC−eUnaG2-expressing strains, cells were resuspended in PBS containing10 μM bilirubin and 1 μg/ml Nile Red, and incubated for 5 min. The suspensions were washed with PBS before observation. Cells were examined with a fluorescence microscope (Axio Observer 7; Zeiss, Oberkochen, Germany) equipped with a Plan-Apochromat 100×/1.40 Oil Ph3 M27 objective lens and GFP (excitation/emission filters, 450−490/500−550 nm) and DsRed (excitation/emission filters, 538−562/570−640 nm) filter sets. Images were processed using ZEN 3.2 software (Zeiss).

### 2.6 Biofilm observation using confocal laser scanning microscopy

*P. gingivalis* and *F. nucleatum* were inoculated into 500 μl of BHI-HM in a poly-L-lysine-coated glass-bottom dish (SCC-018; Matsunami Glass, Osaka, Japan) at the OD600 of 0.08 and 0.04, respectively, and incubated at 37 °C for 2 days under anaerobic conditions. Single-species biofilms were prepared in the same way using the corresponding inoculum. Before observation, the medium was replaced with 500 μl of fresh BHI-HM containing 1 μg/ml FM4-64 and 10 μM bilirubin. Biofilms were observed using a Zeiss LSM900 confocal microscope equipped with a Plan-Apochromat 10×/0.45 M27 objective lens, an LED laser generator and gallium arsenide phosphide photomultiplier tube detectors. An excitation wavelength of 488 nm was used for both Td-eUnaG2 and FM4-64, and emission was collected at 495−550 nm (Td-eUnaG2) and above 570 nm (FM4-64). Images were processed using ZEN 3.2 software (Zeiss).

## 3 Results

### 3.1 Selection of a constitutive promoter for reporter gene expression

A comparison between fluorescent reporters requires a gene expression platform in which transcription is sufficiently strong to detect and remains stable throughout cell growth, so that differences in signal intensity are attributable to the reporter protein itself rather than to variations in promoter activity. Based on previous *P. gingivalis* transcriptomic data (Hirano *et al*., 2012), we selected and examined three promoters: those of *PGN_0895* (encoding a ferredoxin, fdx), *PGN_0235* (encoding HU), and *PGN_0729* (encoding an OmpA-family outer membrane protein 41, Omp41). A single copy of the nano-luciferase gene (*Nluc*) was integrated under each promoter into the intergenic region between *PGN_0032* and *PGN_0033* on the chromosome of *P. gingivalis* strain ATCC 33277 (Figure 1 A). Single-copy chromosomal integration was chosen in preference to a replicative plasmid to avoid copy-number variation and the need for continuous antibiotic selection, both of which confound quantitative comparisons between strains.

Growth of the reporter strains in liquid brain-heart infusion supplemented with hemin and menadione (BHI-HM) was indistinguishable from that of the parental strain, indicating that neither the integration event nor Nluc expression imposed a detectable fitness cost (Figure 1B). Bioluminescence was measured at 16 h (the mid-exponential phase), 24 h (the transition to the stationary phase), and 32 h (the stationary phase). All three promoters supported *Nluc* transcription at every time point examined, confirming that each of them is constitutively active under our culture conditions. Importantly, P_*fdx*_ (the promoter for *PGN_0895*) yielded the highest bioluminescence throughout growth (Figure 1C). Therefore, P_*fdx*_ was adopted as the standard promoter for all subsequent fluorescent reporter constructs, which were integrated at the same chromosomal locus so that the strains compared below differed only in the coding sequence of the reporter gene.

### 3.2 Benchmarking of oxygen-independent fluorescent reporters in *P. gingivalis*

We next compared six oxygen-independent green fluorescent reporters that are derived from different species. Promiscuous fluorescence-activating and absorption-shifting tag (pFAST) is a fluorescent reporter whose spectral properties are tunable by the choice of fluorogen (Benaissa *et al*., 2021); here we used (Z)-5-(4-hydroxy-3-methylbenzylidene)-2-thioxothiazolidin-4-one (HMBR), which emits green fluorescence. A flavin mononucleotide (FMN)-binding fluorescent protein (FbFP) is derived from *Pseudomonas putida*, which utilizes the intracellular FMN as the fluorogen (Drepper *et al*., 2007). UnaG (Kumagai *et al*., 2013), eUnaG (Yeh *et al*., 2017), eUnaG2 (Zahradník *et al*., 2021), and a tandem derivative of eUnaG2 (Td-eUnaG2) are bilirubin-binding proteins derived from the Japanese eel. Each reporter gene was placed under P_*fdx*_ and integrated at the *PGN_0032*–*PGN_0033* locus.

*P. gingivalis* strains expressing these fluorescent proteins were grown on enriched tryptic soy agar supplemented with hemin and menadione (eTSB-HMA) under anaerobic conditions. Colonies were scraped from the plates and resuspended in PBS, adjusted to an optical density of 1.0 at 600 nm (OD_600_). The appropriate fluorogens were added to the cell resuspensions. After a 10-min incubation, fluorescence was measured on a microplate reader. pFAST and FbFP produced only weak fluorescence above the background of the parental strain (Figure 2A). By contrast, the fluorescence intensities of UnaG variants were substantially stronger, increasing in the order of UnaG, eUnaG, and eUnaG2, consistent with the successive engineering steps. Td-eUnaG2, a tandem form of eUnaG2 developed in this study, was the brightest reporter tested here, exceeding monomeric eUnaG2.

It is worth emphasizing that this comparison was made at defined cell density, with a single genomic copy of each reporter driven by the same promoter and integrated at the same site. Therefore, the differences in Figure 2A reflect the properties of the reporter proteins, including their molecular brightness and folding efficiency in the *P. gingivalis* cytoplasm.

### 3.3 Bilirubin dependence of eUnaG2 and Td-eUnaG2 fluorescence

Because eUnaG2 and Td-eUnaG2 emerged as the most promising reporters, we characterized their ligand requirements in more detail. Strains expressing eUnaG2 or Td-eUnaG2 were grown on eTSB-HMA, resuspended in PBS, and exposed to a range of bilirubin concentrations before the fluorescence measurement. Both reporters showed a dependence on exogenous bilirubin (Figure 2B). Fluorescence rose steeply with increasing ligand concentration, and peaked at approximately 6.25 and 12.5 μM bilirubin for Td-eUnaG2 and eUnaG2, respectively. Td-eUnaG2 retained its brightness advantage over eUnaG2 across the dose range. However, above 12.5 μM, fluorescence declined rather than plateaued, producing a biphasic dose-response curve. Probably owing to its insolubility, the decline may reflect bilirubin aggregation at higher concentrations, thereby preventing cellular penetration. This behavior defines a practical working range for the reporter: bilirubin supplementation should be 6.25−12.5 μM, and we therefore used 10 μM bilirubin as the standardized condition for eUnaG2 and Td-eUnaG2 fluorescence.

### 3.4 Microscopic detection of fluorescence in single cells

Plate reader measurements represent the average signal from a bulk population and do not indicate whether a reporter is sufficiently bright for single-cell imaging, which is the principal motivation for developing these tools. We therefore examined the fluorescent reporter-expressing strains via a fluorescence microscope equipped with a GFP filter set (Figure 3). The eUnaG2- and Td-eUnaG2-expressing strains were readily visualized as discrete, uniformly labeled rod-shaped cells whose outlines corresponded to those observed under phase-contrast microscopy, with a signal-to-noise ratio sufficient to detect individual bacteria. Fluorescence was distributed throughout the cytoplasm without aggregation, suggesting that these fluorescent proteins are soluble in the *P. gingivalis* cells. By contrast, pFAST and eUnaG signals were detected but were too weak to yield a usable signal-to-noise ratio under the same imaging conditions, even though they were slightly detectable in the bulk measurements on the microplate reader (Figure 2A). This discrepancy illustrates that bulk fluorescence and single-cell detectability are not always interchangeable. Additionally, FbFP and UnaG were undetectable under fluorescence microscopy. Taken together, these results confirmed that eUnaG2 and Td-eUnaG2 are suitable for single-cell imaging applications in *P. gingivalis*.

**Figure 3.**
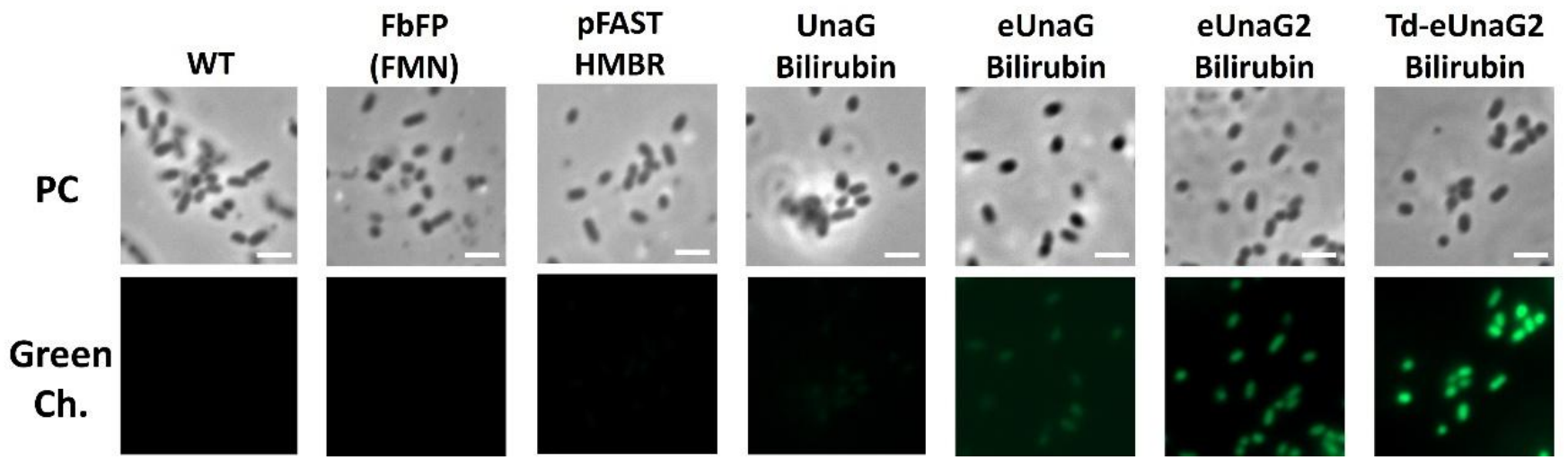
Fluorescence microscopy of the reporter-expressing strains. The *P. gingivalis* cells used for the fluorescence measurements in Figure 2 were examined with a fluorescence microscope using a GFP filter set. PC, phase contrast; Green Ch, image acquired using the GFP filter set. Scale bar, 2 μm.

### 3.5 Blood-supplemented medium provides sufficient bilirubin for eUnaG2 fluorescence

A requirement for exogenous fluorogens may limit the practical use of these fluorescent reporters in experiments such as *in vivo* or *in situ* observations. In the course of routine cultures, we noticed that colonies of the eUnaG2- and Td-eUnaG2-expressing strains fluoresced under blue LED light on blood-containing plates without the deliberate addition of bilirubin (Figure 4). This is because blood contains bilirubin as a product of hemoglobin catabolism. The signal intensity of the eUnaG2- and Td-eUnaG2-expressing strains grown on the blood agar (BHI-HMBA) was higher than that of the strains resuspended in PBS supplemented with 10 μM bilirubin after cultivation on eTSB-HMA (Figure 2A, blood). On the other hand, as expected from the results shown in Figures 2 and 3, the eUnaG2- and Td-eUnaG2-expressing strains grown on eTSB-HMA fluoresced under blue LED light in the presence of bilirubin, whereas the wild-type strains did not. These observations indicate that the bilirubin present in blood-supplemented medium is sufficient to charge eUnaG2 and Td-eUnaG2 *in situ*, and suggest the considerable practical value of eUnaG2 and Td-eUnaG2, because blood-supplemented media, such as BHI-HMBA, are standard for the routine cultivation of *P. gingivalis*. Under the conventional blood-supplemented growth conditions, these fluorescent reporters become effective without exogenous bilirubin supplementation, and colonies can be screened directly on the plate. This property clearly distinguishes the eUnaG2-based reporters from the others, such as pFAST, which requires synthetic fluorogens that have no counterpart in common culture media.

**Figure 4.**
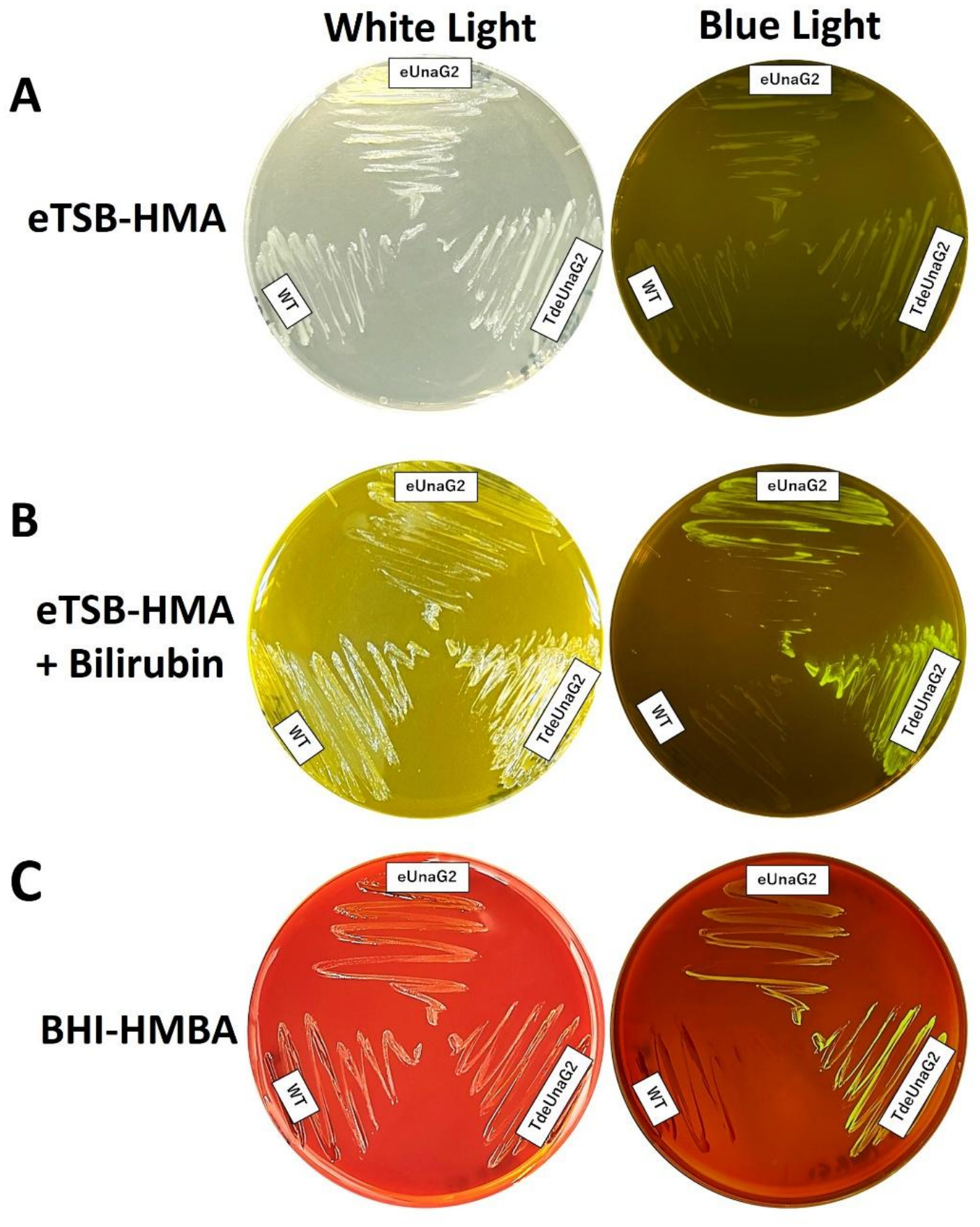
Fluorescence of eUnaG2 and Td-eUnaG2 on agar media. The *P. gingivalis* wild-type, eUnaG2-, and Td-eUnaG2-expressing strains were streaked on eTSB-HMA (**A**), eTSB-HMA supplemented with 10 μM bilirubin (**B**), or BHI-HMBA, which contains 5% defibrinated sheep blood (**C**). The plates were incubated at 37 °C for 2 days under anaerobic conditions. Left, illuminated with white light; right, illuminated with a blue LED transilluminator through an amber filter.

### 3.6 eUnaG2 functions as a translational fusion tag for subcellular localization

In addition to transcriptional reporting, fluorescent proteins are widely used as translational fusion tags to investigate subcellular protein localization. eUnaG2 is attractive for this purpose because of its small size (15 kDa), which minimizes the structural burden imposed on the protein of interest. To test whether eUnaG2 can be used as the fluorescent tag, we fused it to the C-termini of ComEA and ComEC (Figure 5A), which are two membrane proteins that we identified previously as essential for natural competence in *P. gingivalis* (Abe *et al*., 2024). Both are highly conserved among naturally competent bacteria, regardless of Gram-positive or -negative status, and reside in the cytoplasmic membrane via transmembrane domains to translocate exogenous DNA from the periplasm into the cytosol (Dubnau, 1999, Vesel *et al*., 2025). *P. gingivalis* strains expressing ComEA−eUnaG2 and ComEC−eUnaG2 were cultured on BHI-HMBA, and stained with a lipophilic fluorescent dye before imaging to visualize their cellular membranes. In both fusion strains, the eUnaG2 signal was confined to the cell periphery and coincided with the membrane stain, consistent with the predicted membrane localization of ComEA and ComEC (Figure 5B, ComEA− and ComEC−eUnaG2). By contrast, unfused eUnaG2 was localized in the cytosol. The peripheral signal is therefore conferred by the fusion partners, but not by eUnaG2 itself. These results demonstrate that eUnaG2 can be used not only as a transcriptional reporter but also as a fluorescent tag for *in vivo* protein localization, which has been largely inaccessible in *P. gingivalis*.

**Figure 5.**
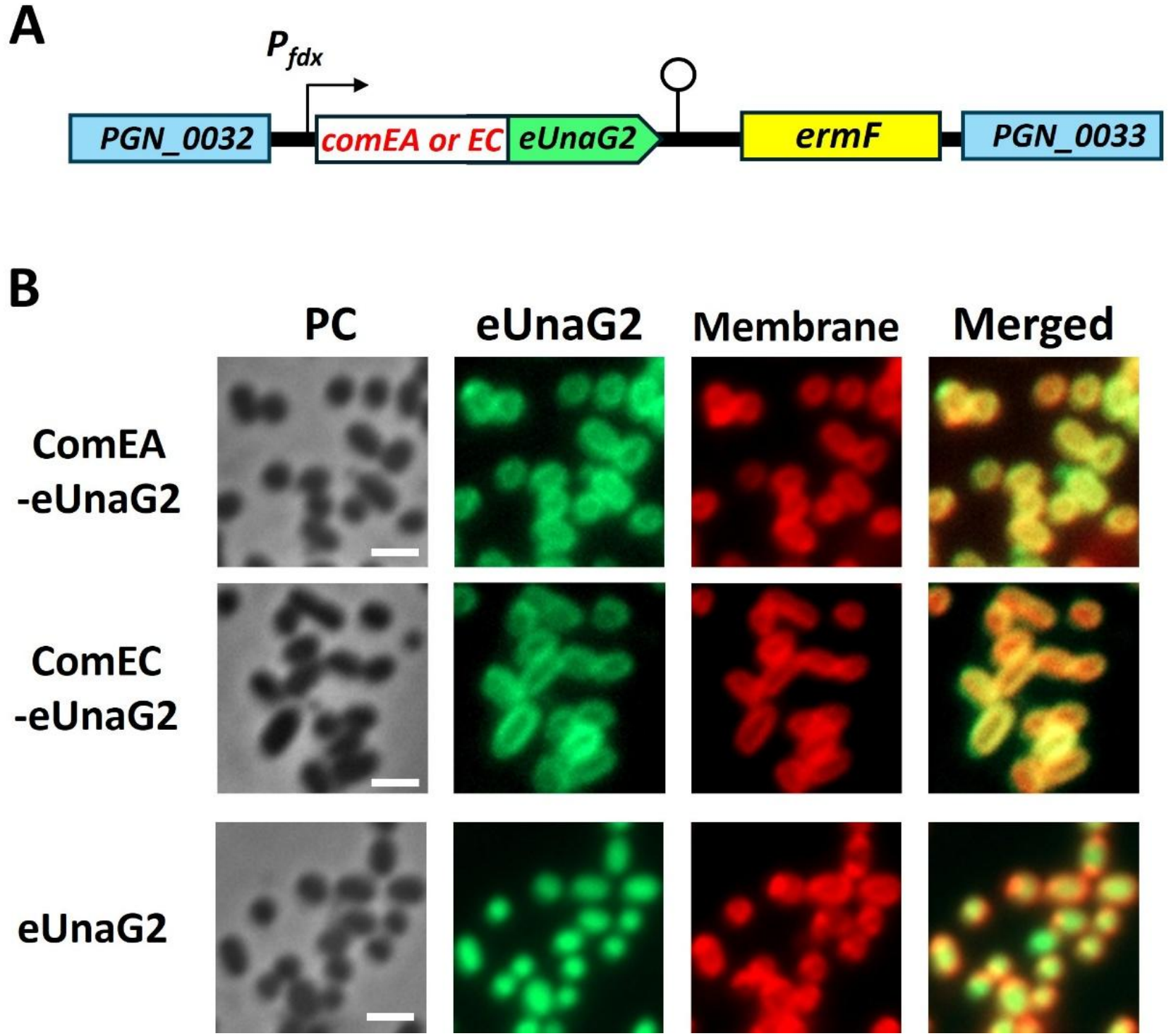
Subcellular localization of ComEA−eUnaG2 and ComEC−eUnaG2. (**A**) Schematic of the eUnaG2 fusions. Translational fusions of *comEA* and *comEC* to *eUnaG2* via a GS linker were expressed under the P_*fdx*_ promoter from the intergenic region between *PGN_0032* and *PGN_0033*. (**B**) Fluorescence microscopy. Colonies of the strains expressing the eUnaG2-fused genes were incubated on BHI-HMBA for 2 days under anaerobic conditions, scraped from the agar plate, and suspended in PBS containing 1 μg/ml Nile Red. The suspensions were washed with PBS to remove excess Nile Red and were examined with a fluorescence microscope using GFP and DsRed filters. PC, phase contrast; eUnaG2, eUnaG2 fluorescence; Membrane, Nile Red fluorescence; Merged, merged images of eUnaG2 and Membrane. Scale bar, 1 μm.

### 3.7 Td-eUnaG2 enables confocal visualization of mono- and dual-species biofilms

*P. gingivalis* exerts its pathogenicity within subgingival biofilms (Hajishengallis *et al*., 2012). Visualizing live cells inside such structures is one of the principal objectives of this study. Because biofilms are optically thick, their visualization typically requires bright cell labeling, we used Td-eUnaG2, the brightest reporter identified in this study. The Td-eUnaG2-expressing strain was inoculated into liquid BHI-HM in glass-bottom dishes and incubated anaerobically for 48 h to allow biofilm formation. The resulting biofilms were examined by confocal laser scanning microscopy (Figure 6, left). Td-eUnaG2 fluorescence clearly delineated the biofilm architecture, enabling three-dimensional reconstruction of the *P. gingivalis* population without immunostaining or chemical conjugation of fluorescent compounds to the cell surface.

**Figure 6.**
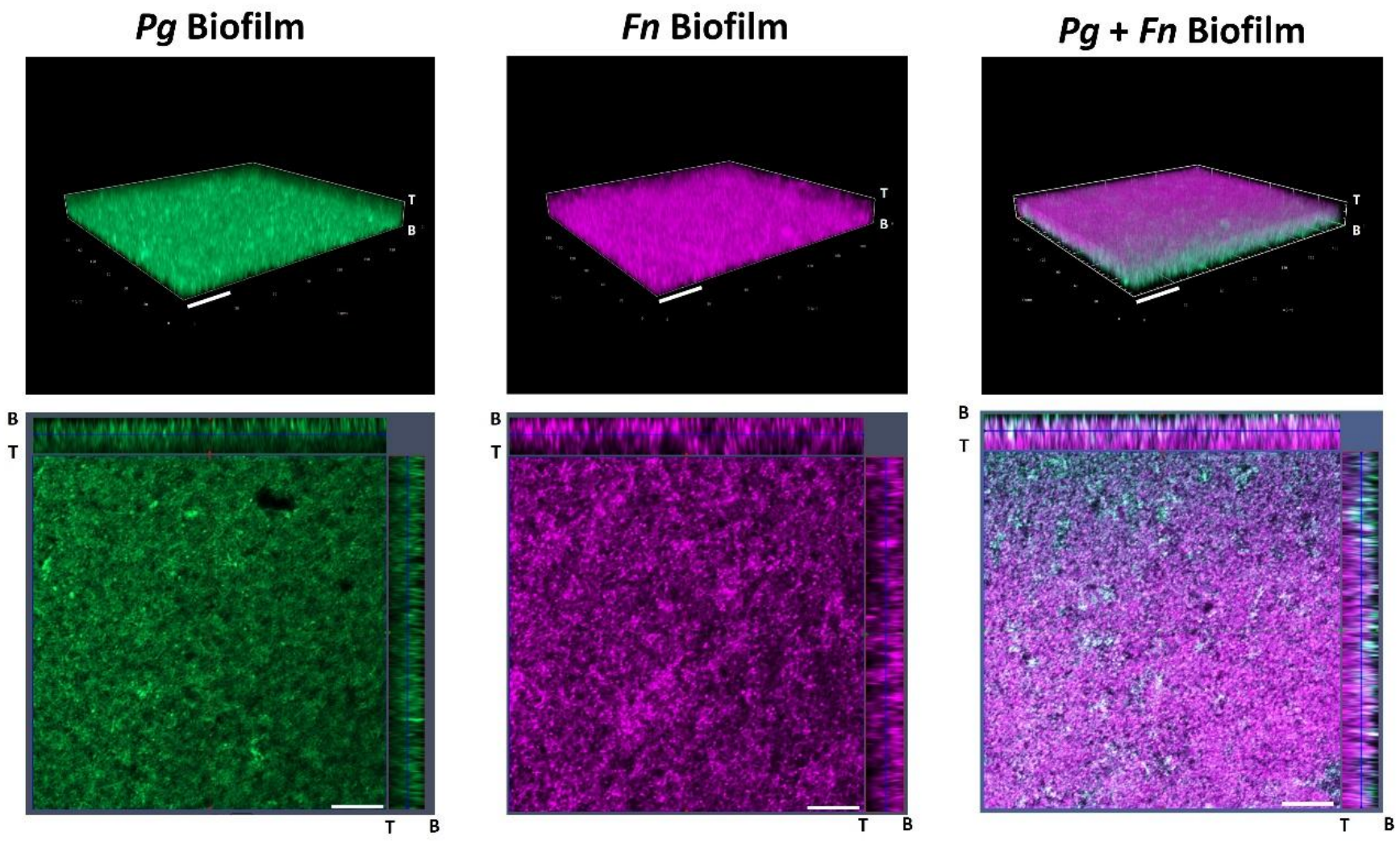
Biofilm imaging of *P. gingivalis* and *F. nucleatum*. *P. gingivalis* expressing Td-eUnaG2 (left), *F. nucleatum* (middle), and a mixture of the two (right) were inoculated into liquid BHI-HM in glass-bottom dishes and incubated at 37 °C for 48 h under anaerobic conditions to allow biofilm formation. Before imaging, planktonic cells were removed by replacing the medium with fresh BHI-HM containing 10 μm bilirubin (Green; for *P. gingivalis* alone and the co-culture) and 1 μg/ml FM4-64 (Magenta; for *F. nucleatum* alone and the co-culture). Image volumes of 213 × 213 × 20 μm were acquired using a Zeiss LSM900 confocal laser scanning microscope. T and B indicate the top and bottom of the dishes. Scale bars, 30 μm.

Because subgingival biofilms are polymicrobial, we subsequently examined whether the reporter permits species discrimination in a mixed microbial community, using *Fusobacterium nucleatum* strain ATCC 23726 as a partner species. *F. nucleatum* is an oral bacterium that bridges early and late bacterial cells colonizing dental plaques (Brennan & Garrett, 2019). As the *F. nucleatum* strain carries no fluorescent reporter, its biofilm was visualized by staining with FM4-64 (Figure 6, middle). The Td-eUnaG2-expressing *P. gingivalis* and *F. nucleatum* were co-cultured in the liquid BHI-HM, and the resulting two-species biofilm was then counterstained with FM4-64 (Figure 6, right). The Td-eUnaG2 genetic label resolved *P. gingivalis* alone, whereas FM4-64 stained both species and the whole biofilm. This suggested a dual-species architecture in which *F. nucleatum* overlaid a layer of *P. gingivalis* on the glass surface. These experiments establish Td-eUnaG2 as a practical label for *in vivo* tracking of *P. gingivalis* within multispecies anaerobic biofilms.

## 4 Discussion

Fluorescent protein technology has enabled spatiotemporal analysis of protein expression and localization in a wide range of organisms both *in vivo* and *in vitro*. The obligate anaerobic lifestyle of *P. gingivalis* has long excluded it from cell imaging approaches that employ fluorescent proteins, because conventional fluorescent proteins such as GFP require molecular oxygen for chromophore maturation. We therefore benchmarked six oxygen-independent reporter candidates expressed as single chromosomal copies under a constitutive promoter in *P. gingivalis* (Figure 1). We found that UnaG-family proteins were substantially brighter than the other reporters (Figure 2). eUnaG2 and Td-eUnaG2 were bright enough for single-cell imaging (Figure 3). By contrast, pFAST exhibited only weak fluorescence, although it is an attractive reporter because its fluorescence is tunable via fluorogens derived from 4-hydroxybenzylidene rhodanine (Benaissa *et al*., 2021). The fluorogens for pFAST are synthetic compounds, and their permeability across cell membranes is not necessarily guaranteed in all organisms; thus, the weak signal may reflect limited permeability of HMBR in *P. gingivalis*; alternatively, it may reflect active efflux. FbFP utilizes the intracellular FMN pool and needs no supplementation. Although this feature has made it an appealing option for anaerobes, the FbFP signal was too weak for detection in either bulk measurement or single-cell imaging in this study, despite its use in *P. gingivalis* (Choi *et al*., 2011). One possible explanation for this is gene dosage: we expressed FbFP from a single chromosomal copy, whereas the earlier study used a pT-COW-derived plasmid, which likely raised expression to a detectable level.

As shown in Figure 2A, the stepwise increase in brightness from UnaG to eUnaG and eUnaG2 mirrors the improvements reported in heterologous systems (Kumagai *et al*., 2013, Yeh *et al*., 2017, Zahradník *et al*., 2021), indicating that the engineered gains translate to this organism. The additional gain conferred by the tandem configuration in this study is consistent with Td-eUnaG2 carrying two independent bilirubin-binding sites per polypeptide, approximately doubling the chromophore content per expressed molecule. The trade-off is a larger tag; therefore, we used monomeric eUnaG2 for fusion experiments (Figure 5) and reserved Td-eUnaG2 for biofilm imaging (Figure 6), in which maximal brightness is the dominant consideration. However, Td-eUnaG2 may also serve as a useful fluorescent tag for detecting low-copy-number proteins in living cells if the fusion partner tolerates the larger tag without conformational disruption.

UnaG-family proteins, including eUnaG2 and Td-eUnaG2, are charged by bilirubin and emit green fluorescence (Kumagai *et al*., 2013). Notably, they can be charged by blood-supplemented medium (*e.g*., BHI-HMBA) without any deliberate addition of the ligand (Figure 4). This feature removes much of the inconvenience typically associated with ligand-dependent reporters, because blood-containing media are already standard for *P. gingivalis*. Colonies expressing eUnaG2 or Td-eUnaG2 can be screened directly, and biofilms or infection samples could be imaged without a ligand-loading step. In addition, when exogenous bilirubin is required, it is relatively inexpensive compared with other fluorogens, such as HMBR for pFAST.

We confirmed the peripheral localization of ComEA and ComE by using eUnaG2 as the fluorescent tag (Figure 5). The availability of the translational fluorescent tag opens new avenues in the cell biology of *P. gingivalis*. For instance, it enables direct visualization of divisome dynamics during cell division, protein secretion via the T9SS, and fimbrial assembly. Although we used a single constitutive promoter for the reporter expression in this study, future applications using transcriptional fusions to *eUnaG2* would provide a powerful tool for examining gene expression heterogeneity. Using traditional bulk transcriptomic and proteomic methods, gene expression is averaged across a population, and samples are destroyed (Elowitz *et al*., 2002). Therefore, such methods cannot distinguish a uniform shift in gene expression from a change in the proportion of cells in an alternative state (Ackermann, 2015). This is particularly relevant given that *P. gingivalis* generates phenotypically distinct subpopulations: bistable populations that differ in epithelial cell invasion and Arg-gingipain activity have been described (Suwannakul *et al*., 2010), and spontaneous non-pigmented variants arise during prolonged culturing (McKee *et al*., 1988). eUnaG2 and Td-eUnaG2 reporters offer a non-destructive means to investigate such subpopulations at single-cell resolution under strictly anaerobic conditions.

Confocal imaging highlighted the advantage of oxygen-independent Td-eUnaG2, enabling three-dimensional live-cell observation in anaerobic biofilms (Figure 6) and overcoming the limitations of conventional fluorescent proteins and endpoint methods. Additionally, combining this genetically encoded label with a counterstain successfully distinguished *P. gingivalis* and *F. nucleatum* in a dual-species biofilm. However, *F. nucleatum* was identified only by subtraction, because the FM4-64 counterstain labels both species. This approach therefore cannot resolve communities of three or more species, a limitation that matters because natural subgingival biofilms are polymicrobial. For future applications, multicolor imaging with a second, spectrally distinct, oxygen-independent reporter, including bilin-binding far-red fluorescent proteins (Rodriguez *et al*., 2016, Chia *et al*., 2020), would enable simultaneous tracking of multiple species to study spatial organization and competition in biofilms. However, as *P. gingivalis* accumulates porphyrins, which are intrinsically red-fluorescent (Yan *et al*., 2021), the autofluorescence background will require careful characterization.

In summary, eUnaG2 and Td-eUnaG2 are bright, oxygen-independent reporters for *P. gingivalis* that can be used for bulk measurement, single-cell microscopy, protein localization, and biofilm imaging, and they are conveniently charged by the bilirubin present in standard blood-containing media. They address a long-standing technical barrier in this keystone pathogen. These reporters should enable investigation of gene expression dynamics, protein localization, and population heterogeneity that have hitherto been inaccessible in obligate oral anaerobes.

## Data availability

All data presented in this paper are available upon request from the corresponding author.

## Acknowledgments

This work was supported by the Japan Society for the Promotion of Science (KAKENHI, grant number 26K10024) and by Kao Research Council for the Study of Healthcare Science (2025).

## Author contributions

KA developed the concept of this study and wrote the manuscript. KA and HY performed the experiments. KA, HY, RN, TY, and YA analyzed data and edited the manuscript.

## Statement

The authors declare that they have no competing interests.

## Notes

### Competing Interest Statement

The authors have declared no competing interest.

