## Supplementary material for "Benchmarking oxygen-independent fluorescent reporters in *Porphyromonas gingivalis*: eUnaG2 and its tandem derivative enable single-cell and biofilm imaging": SI

**Table S1.**

Strains used in this study.

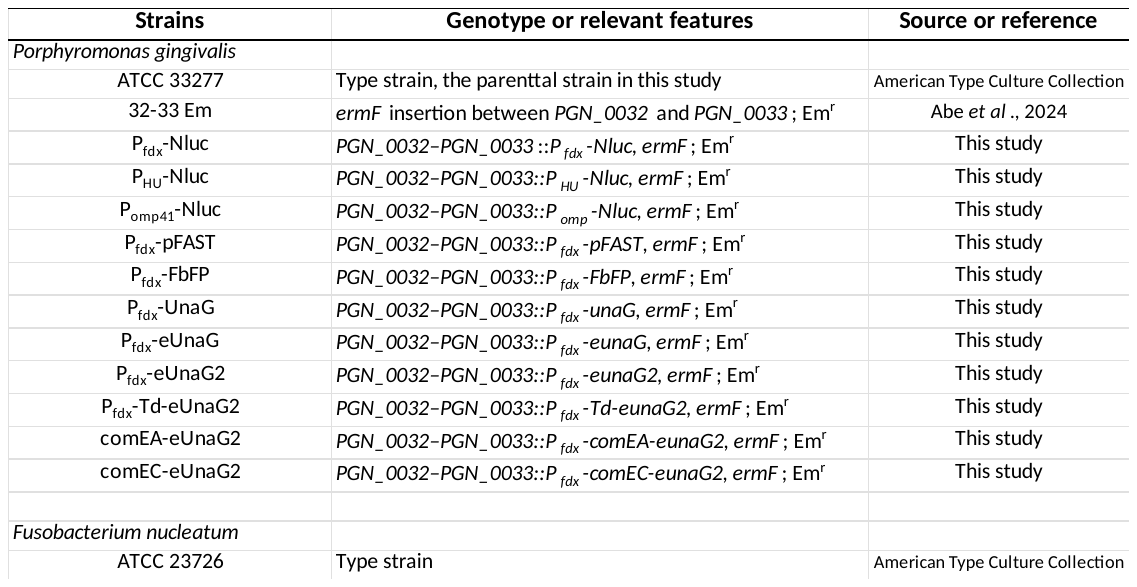

**Table S2.**

Primers used in this study.

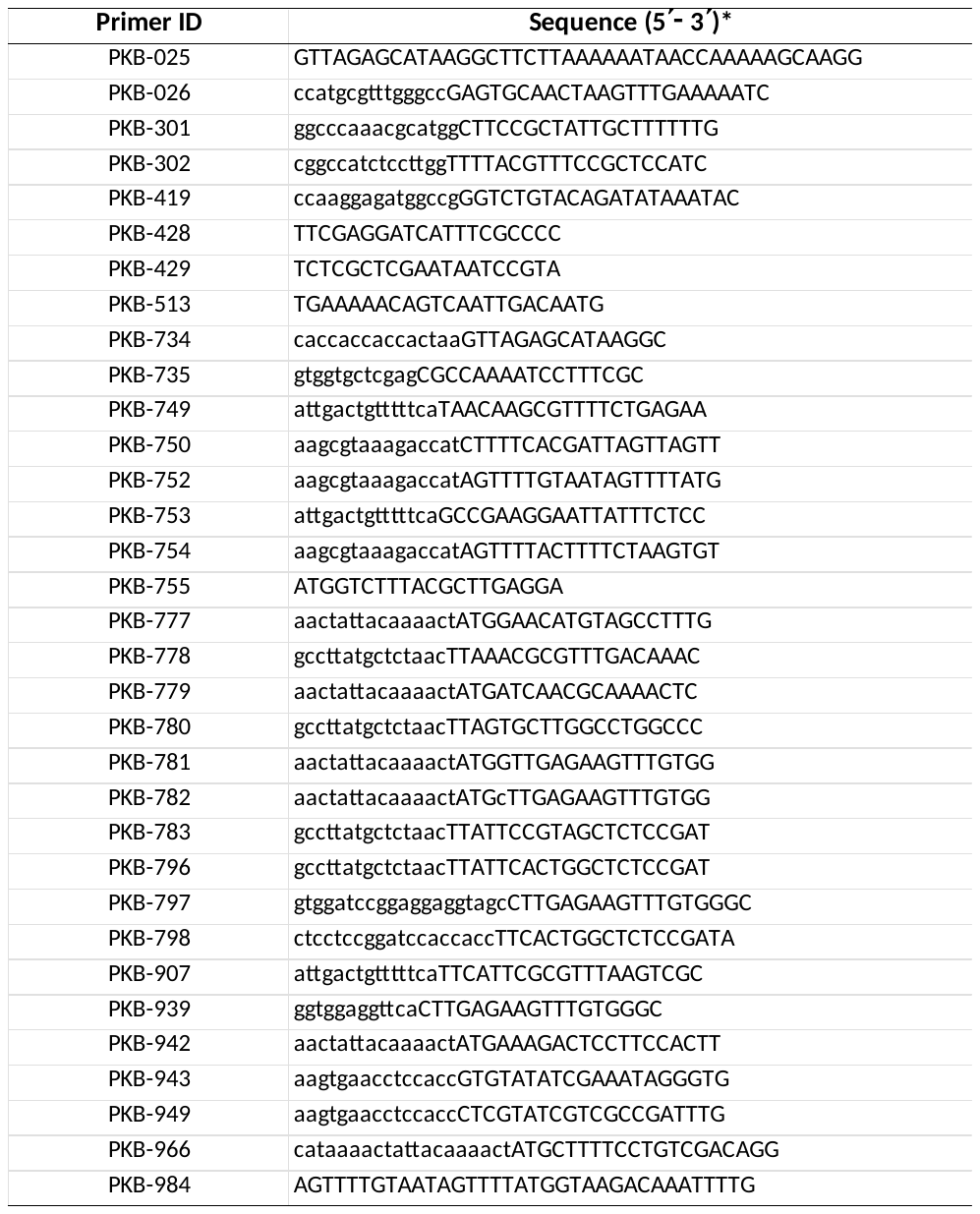
*Engineered nucleotides are shown in lower letters.

**Table S3.**

Reporter genes used in this study.

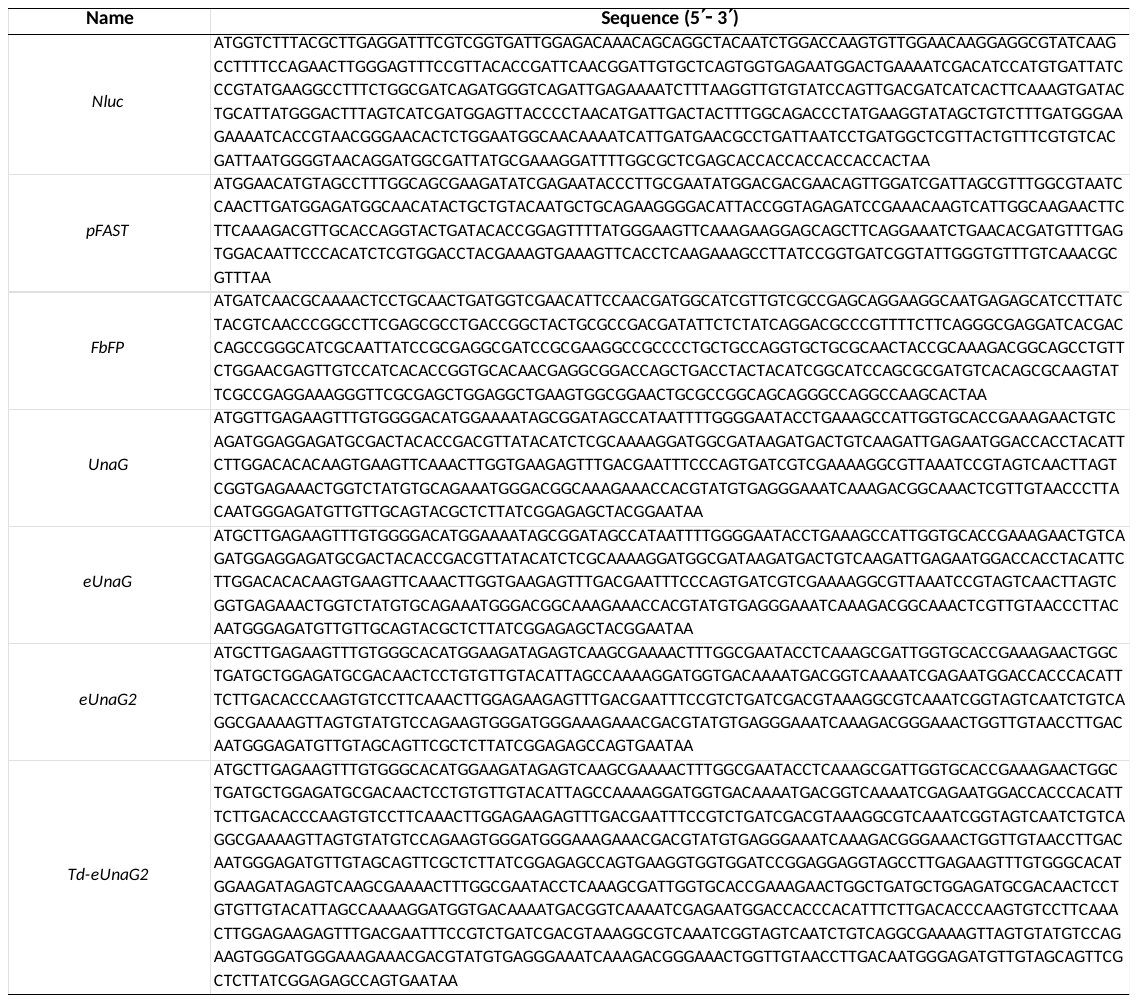
